# Spacelab: Scalable cloud native data visualization to enable sharing of large spatial transcriptomics data collections

**DOI:** 10.64898/2026.12.10.772731

**Authors:** Christian La France, Zach Thomson, Autumn Kelsey, Ed Johnson, Peter J. Skene, Paul Meijer, Lucas T. Graybuck

## Abstract

**Overview:** *Motivation:* Large-scale studies of spatial transcriptomics and proteomics datasets are becoming more common, unlocking new insights in’o the organization of tissues in real spatial context. However, few spatial biology viewers exist that scale to large cohorts with many cells per sample, catalog samples with extensive metadata, and allow easy sharing of views.

*Results:* We developed Spacelab, a scalable cohort-level spatial viewer which brings together powerful open source visualization tools and community standards. Spacelab enables visualization of large galleries of spatial data samples, and scales to > 1 million cells per sample, all within the user’s web browser. Flexible data preparation, local and hosted deployment, and sharing tools make Spacelab a useful tool for collaborative spatial biology.

*Availability:* Spacelab and its documentation are available under the MIT license on Github at https://github.com/aifimmunology/spacelab/. Live demos of Spacelab are hosted at https://apps.allenimmunology.org/aifi/tools/spacelab/.

## Introduction

Commercial spatial transcriptomics and spatial proteomics assays, including CellDIVE (Leica), Xenium (10x Genomics), Atera (10x Genomics), and MERSCOPE (Vizgen), have greatly increased the accessibility of high-resolution spatial data generation. The spatial and visual qualities of these experiments and subsequent analyses, including cell segmentation, cell type and neighborhood identification, clustering, spatial domain identification, and comparisons across imaging and transcript properties require nuanced, multi-layered, and high content visualization tools.

Many of the currently available tools that serve users of these assays meet the needs of individual analysts by using local frameworks for visualization, where both the data and visualization software need to be installed on a specific local computer. However, the ability to share these results with colleagues or with the public are limited by the requirement that each user download and install software and the (usually very large) spatial data.

Recent developments in spatial software include the use of cloud-native data formats, such as OME-Zarr (Moore *et al*. 2023), easing the bottleneck of large data downloads, and use of web browser-based visualization tools to remove barriers associated with local software installation and data sharing. However, many of these tools still focus on individual sample visualization, though spatial biology projects frequently benefit from the use of multiple related or contrastive samples, revealing a need for multi-sample galleries.

To meet these diverse needs for shared spatial data visualization, we developed SpaceLab, a scalable web browser-based visualization tool that serves galleries of cloud-hosted or locally-hosted spatial datasets, is compatible with multiple spatial assays, and implements a user-friendly multilayered visualization toolkit for everything from immunofluorescense, H&E staining, bright field microscopy, cell segmentations, and spatial transcript positions. Cell-level, transcript-level, multi-transcript, heatmap, and 2D projection visualization modes enable a diverse range of spatial interrogations.

SpaceLab uses emerging standards for spatial data formats, including OME-Zarr (Moore *et al*. 2023) and SpatialData (Marconato *et al*. 2025), enhanced by easily implemented optimizations for rapid access and visualization, and is containerized for use in both local and cloud-deployed settings. If hosted on the web, SpaceLab enables sharing of specific views using simple copy-and-paste web links and downloads of high quality snapshot images for use in figures and presentations. Careful optimization allows even large-scale datasets to be accessible on modern mobile devices.

Spacelab allows users to share large collections of spatial data where the data live without the need to upload data to a dedicated server. Sensitive or unpublished data can be viewed or shared locally with the PyPi package or hosted on a private server. We hope that SpaceLab will enable researchers of all skill levels to effectively browse and utilize spatial transcriptomics and proteomics data.

## Implementation

### Multi-Platform Data Schema

The spatial data format landscape is evolving rapidly as new methods are developed to obtain and store spatial transcriptomics and spatial proteomics results. Spacelab currently supports two related Zarr-based formats emerging as standards in the field: OME-Zarr (Moore *et al*. 2023) and SpatialData (Marconato *et al*. 2025) (Figure 1A). In the first format, an OME-Zarr multi-scale image pyramid can be supplemented by an AnnData Zarr group of cell-level data (segmentation boundaries, annotations and a per-cell expression matrix) and a group of per-gene transcript coordinates. These groups (called “cells/” and “transcripts/”) are stored within the same root Zarr as multi-scale images for convenience. Spacelab’s conversion pipeline writes this layout from 10x Genomics Xenium run output directories and optional cell annotations supplied as AnnData (.h5ad) or CSV files. A companion script converts Leica CellDIVE OME-TIFF images to an OME-Zarr to be viewed in the app. The other supported format, SpatialData, builds on the OME-Zarr standard with standardized elements for cell- and transcript-level data: shapes are stored as GeoParquet, points stored as Parquet, and annotation tables stored as AnnData-Zarr (Virshup *et al*. 2024). SpatialData is the recommended format for most users of Spacelab.

**Figure 1.**
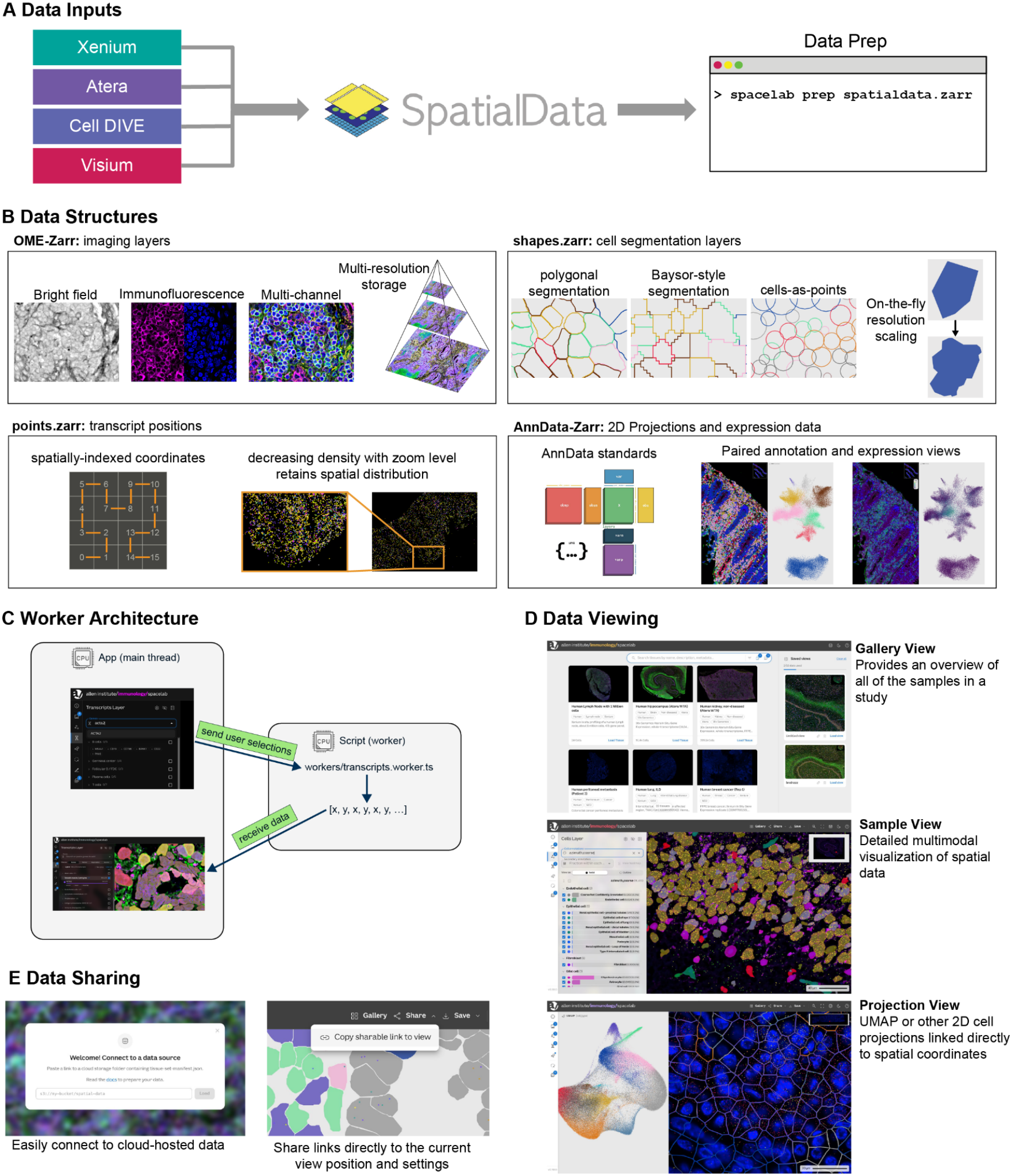
Features and architecture of Spacelab. **A**. Spacelab utilizes the SpatialData framework to enable use of multiple spatial data assays with simple implementation of optimization for users. **B**. To handle multiple data types, Spacelab uses OME-Zarr, shapes.zarr, points.zarr, and AnnData-Zarr structures. **C**. Spacelab uses a web worker architecture to offload expensive operations and keep the UI responsive to user input. **D**. Data from studies can be viewed at multiple levels to enable access to many samples (gallery view), detailed spatial visualization (sample view), and linked 2D projections of cell-level data (projection view). **E**. Data sharing is enabled by direct linking to preprocessed data in the cloud and by the generation of links for sharing the exact app state that a user is viewing.

For SpatialData stores, the optional, but recommended, `spacelab prep` command can be used to rewrite cell segmentation polygons and transcript points into arrays that are optimized for Spacelab (Figure 1A-B). Polygon vertices are stored as a flat array of interleaved coordinates with a fixed number of vertices per cell, so each cell sits at a known index offset and lower-resolution views are produced at render time by skipping vertices rather than from stored copies (shapes.zarr; Figure 1B). Each transcript is also stored once and sorted at three levels: first by gene, then by level of detail, then by position along a Hilbert curve on a grid over the tissue (points.zarr; Figure 1B). For each gene, a transcript is assigned to a level of detail by hashing a per-transcript key, such that each level contains a random subsample of transcript points approximately preserving point density at each level. This allows for multi-resolution views and spatial region queries without nested pyramids or duplicated points. Both are standard Zarr arrays and can be read with conventional array operations. In SpatialData stores they are written as Zarr stores alongside their Parquet counterparts in the `shapes/` and `points/` groups. The original Parquet elements are left unchanged.

### Architecture

Spacelab consists of a static file server and a browser-based client. The server performs no per-request computation. The Docker image runs a minimal Express server on the Bun runtime, and the pip-installable `spacelab` package serves the same built client. Both serve the client, the Zarr stores and a JSON manifest from a data directory with HTTP range support, and the client can also load data directly from Google Cloud Storage or Amazon S3. The client is written in TypeScript and React, and uses Viv (Manz *et al*. 2022) to retrieve and render image pyramids tile by tile and deck.gl (Wang 2019) to render polygon, point and heatmap layers. Cell and transcript work is accomplished by web workers: building GPU buffers for the cells in view, sampling transcript points, reading expression columns for per-cell counts and gene scores, and binning transcripts into density grids. Moving these steps to client-side workers keeps the server simple and reduces the data transferred to the client (Figure 1C; see Scalability Engineering, below). The intended workflow for most users is to install Spacelab from PyPi and view data locally or via a cloud storage URL. However, a production Dockerfile is provided so the app can be easily hosted for multiple users on a private or public server if desired.

The user experience is provided through linked views into a study’s data: a gallery view of all of the tissue samples for a study that can be filtered and searched on sample-level metadata; a tissue view that displays multi-resolution imaging, cell segmentation, and transcript points or density heatmaps; and a projection view, which enables side-by-side examination of 2-dimensional projections of cell-level data (e.g. UMAP) along with the spatial view (Figure 1D).

### Scalability Engineering

Common approaches for displaying layered spatial datasets include eagerly loading all data or lazy loading of specific subsets based on the current viewport. Eager loading results in slow startup and requires large amounts of memory on the client, and lazy tile-on-demand loading can cause significant stuttering due to multiple network round-trips, especially when multiple layers (immunofluorescence, cells, and transcripts) must request new data with each viewport change. Spacelab implements a hybrid approach in which some data are loaded eagerly and some lazily, depending on the trade-offs of each data type. Cell segmentation polygon coordinates tend to be relatively small but have a large GPU render burden. For this reason, the polygon array is downloaded once per tissue, and handed to a web worker for viewport-based operations. Coarse views show low resolution polygons (some vertices are skipped) and finer views show intermediate or full resolution polygons within the viewport.

Transcript points and immunofluorescence tiles are loaded lazily based on user selections and viewport. For transcripts, selecting a gene reads its index and its coarsest level. A user-selected point budget can change the maximum points that will be shown. Zooming or panning then fetches only the deeper-level data as a few coalesced byte ranges. An optional scaling feature can adjust transcripts at coarse views to preserve between-gene density for accurate representation, or it can be disabled to prevent rare genes from being dropped at coarse views.

Multiscaled image tiles are requested as needed based on the viewport by Viv. This balance ensures that network latency does not interfere with responsiveness to pan and zoom changes, while reducing GPU utilization and keeping start-up times in a reasonable range even for large datasets. Nearly all data operations are handled by workers so the main thread stays free for user interactions with the UI, ensuring a smooth experience.

### Sharing and Reproducibility

An important feature for collaborative scientific research is the ability to quickly and easily share results with colleagues. Spacelab implements state sharing by encoding view state and UI parameters into an easily shareable URL (Figure 1E). Users can also quickly and easily download an image of their current view for use in presentations and figures (Figure 1E). Users can also save up to 10 views of interest using browser local storage to resume viewing at a later time. Users can also save “Presets” which store user settings for image channels, cell annotations, and gene selections. These presets can be applied to other tissues in the same tissue set with a single click, allowing for rapid inspection of key characteristics across many individual samples.

### Customization

Spacelab is highly customizable at multiple levels. It can be configured by the person deploying it (the host) through a JSON manifest, documented at https://aifimmunology.github.io/Spacelab/. Per tissue, the manifest describes a tissue collection with arbitrary metadata shown on the gallery card and in the tissue view. Host-defined key-value tags that become filter chips in the gallery, where a type-to-search box also matches any manifest field, so that end users can find specific samples to open in the tissue view. Default image channels, colours and contrast windows, as well as which annotation columns to expose and how cell types nest in the legend can be specified. Named gene groups, alternative cell segmentations, and custom colour palettes for categorical annotations and colour gradients for continuous ones, enable users to align Spacelab visualizations with palettes, views, and results utilized in manuscript figures.

## Applications

As described above, Spacelab is compatible with a variety of spatial transcriptomics assays. To enable exploration of its utility, we provide a gallery of demo datasets at https://apps.allenimmunology.org/aifi/tools/spacelab/. These datasets include both human and mouse spatial transcriptomics assays from Xenium (Janesick *et al*. 2023, Carty *et al*. 2025, Chen *et al*. 2025, Gong *et al*. 2025, Vannan *et al*. 2025), Atera (10x Genomics), and CellDIVE (Korsunsky *et al*. 2022) platforms and range in scale from 34,750 to 1,006,413 segmented cells, with 14 million to 1.4 billion transcripts (Table 1).

**Table 1.**
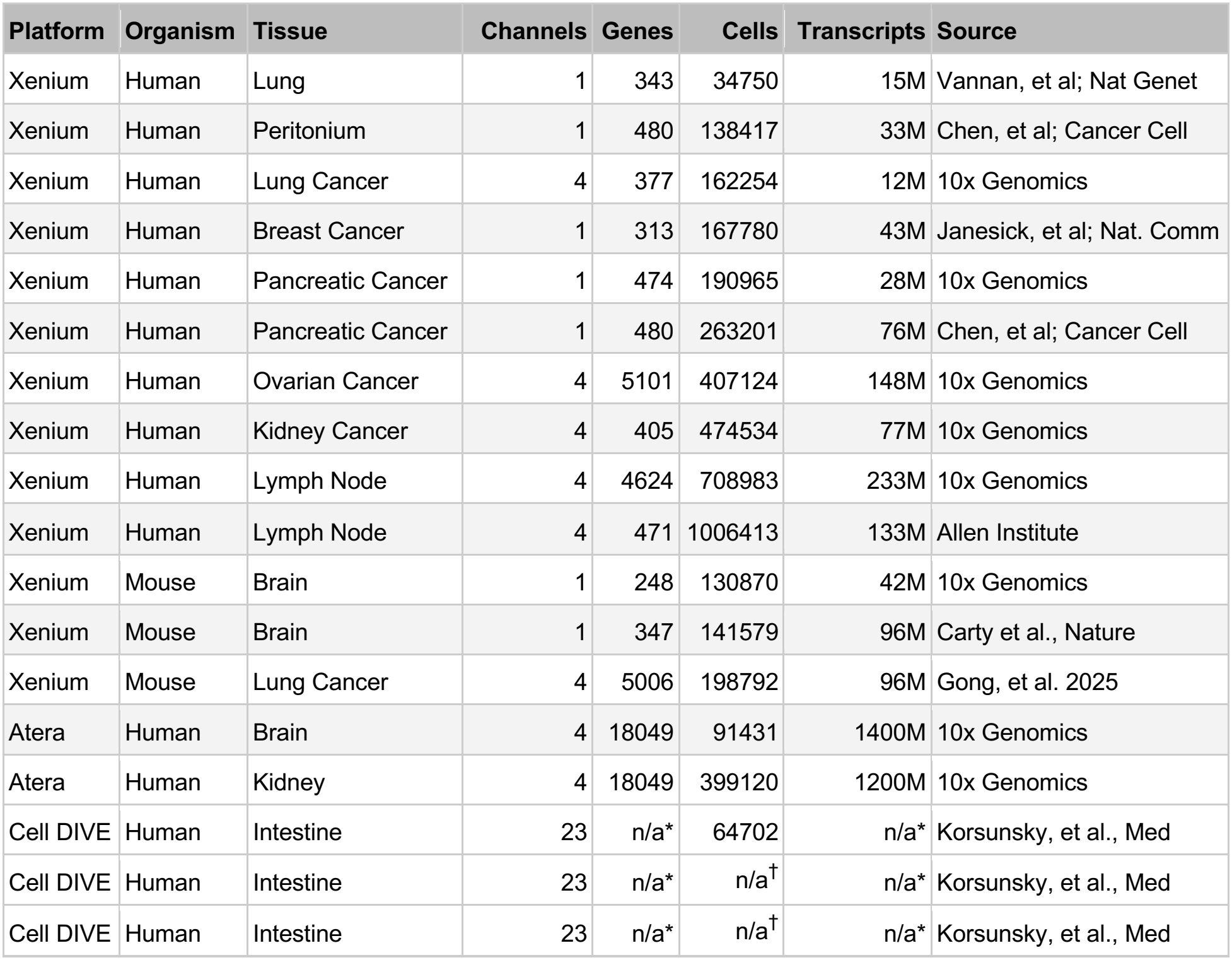
Example datasets provided for Spacelab. *Dataset has no transcriptomic data. ^†^Dataset has no cell segmentations.

| **Platform** | **Organism** | **Tissue** | **Channels** | **Genes** | **Cells** | **Transcripts** | **Source** |
|---|---|---|---|---|---|---|---|
| Xenium | Human | Lung | 1 | 343 | 34750 | 15M | Vannan, et al; Nat Genet |
| Xenium | Human | Peritonium | 1 | 480 | 138417 | 33M | Chen, et al; Cancer Cell |
| Xenium | Human | Lung Cancer | 4 | 377 | 162254 | 12M | 10x Genomics |
| Xenium | Human | Breast Cancer | 1 | 313 | 167780 | 43M | Janesick, et al; Nat. Comm |
| Xenium | Human | Pancreatic Cancer | 1 | 474 | 190965 | 28M | 10x Genomics |
| Xenium | Human | Pancreatic Cancer | 1 | 480 | 263201 | 76M | Chen, et al; Cancer Cell |
| Xenium | Human | Ovarian Cancer | 4 | 5101 | 407124 | 148M | 10x Genomics |
| Xenium | Human | Kidney Cancer | 4 | 405 | 474534 | 77M | 10x Genomics |
| Xenium | Human | Lymph Node | 4 | 4624 | 708983 | 233M | 10x Genomics |
| Xenium | Human | Lymph Node | 4 | 471 | 1006413 | 133M | Allen Institute |
| Xenium | Mouse | Brain | 1 | 248 | 130870 | 42M | 10x Genomics |
| Xenium | Mouse | Brain | 1 | 347 | 141579 | 96M | Carty et al., Nature |
| Xenium | Mouse | Lung Cancer | 4 | 5006 | 198792 | 96M | Gong, et al. 2025 |
| Atera | Human | Brain | 4 | 18049 | 91431 | 1400M | 10x Genomics |
| Atera | Human | Kidney | 4 | 18049 | 399120 | 1200M | 10x Genomics |
| Cell DIVE | Human | Intestine | 23 | n/a* | 64702 | n/a* | Korsunsky, et al., Med |
| Cell DIVE | Human | Intestine | 23 | n/a* | n/a<sup>†</sup> | n/a* | Korsunsky, et al., Med |
| Cell DIVE | Human | Intestine | 23 | n/a* | n/a<sup>†</sup> | n/a* | Korsunsky, et al., Med |

We provide step-by-step documentation for Spacelab usage for datasets from each platform at https://aifimmunology.github.io/Spacelab/, as well as directions for incorporating Skills into a user’s LLM to provide assistance with formatting and configuration.

### Limitations

Spacelab is primarily a data visualization platform and offers limited analysis capabilities. The only in-app calculations available to date are weighted gene scores and computation of regional cell and transcript quantities via the lasso or expression gradient tools. Spacelab utilizes WebGL to render canvas elements which may not perform well on older devices. The app is almost entirely client-side to ease hosting burdens on users, which makes performance reliant on device specifications on the user side. Immunofluorescence image layer controls (color picker, contrast limits, and gamma correction) are not as comprehensive as those offered by some more imaging-focused tools in this domain. We currently support spatial data from 10x Genomics Xenium, Atera, and Visium, as well as Leica CellDIVE. Other modalities saved as SpatialData Zarrs may work but compatibility is not guaranteed. We welcome suggestions for new data types with specific requirements that are not yet met by Spacelab.

## Conclusions

Spacelab is a highly scalable, multimodal spatial data viewer - both across the number of samples used in a study, and for the number of cells and layers utilized per sample - thanks to careful balancing of data loading and utilization of the excellent Viv and deck.gl frameworks. Spacelab joins a growing landscape of local and browser-based spatial visualization tools, including Napari (Selzer *et al*. 2023), Celldega (Fernandez *et al*. 2026), spatialscape (Totty 2026), PointillViz (Gargoori Motlagh *et al*. 2026) and commercial offerings such as Xenium Explorer (10x Genomics) and Aivia (Leica), that seek to make spatial data more accessible to those who generate, analyze, and explore these modalities. In developing Spacelab, we have emphasized ease of use and implementation, data exploration, customization, and easy sharing of specific views to enable scientists of all computational skill levels to investigate a growing galaxy of spatial transcriptomics data.

## Acknowledgments

The authors thank Paul Mariz and the Allen Institute for Immunology Software Development team for computational support. We thank Kathleen Abadie, Maximilian Heeg, and Adam Savage for user testing and feedback.

We utilized generative artificial intelligence (Anthropic Claude Science, Opus 5) to review text and suggest edits for clarity and brevity that were manually reviewed and integrated by the authors. A generative coding agent (Anthropic Claude Code, Sonnet and Opus 4.6, 5.0, and 5.5) was used for assistance with UI refinement and feature implementation. Changes suggested by Claude Code were reviewed prior to incorporation into the Spacelab codebase.

This research was supported by the Allen Institute, founded by Jody Allen – chair and co-founder of Allen Family Philanthropies, and the late Paul G. Allen – investor, philanthropist, and co-founder of Microsoft. We gratefully acknowledge their vision and generosity, which make this work possible.

